# Determinants and Dynamics of HBV DNA Integrations in Hepatocyte Models

**DOI:** 10.64898/2026.11.25.769257

**Authors:** Maria Bousali, Georgios Dangas, Georgia Papadopoulou, Vasiliki Pogka, Antonis Athanasiadis, Evgenia Moschogianni, Taylor M. Shue, Kenneth C. Levenson, Yichen Zhou, Chenhui Zou, Dimitrios Paraskevis, George Papatheodoridis, Urania Georgopoulou, Ype P. de Jong, Eleftherios Michailidis, Timokratis Karamitros

**Author notes:** Corresponding author*: Timokratis Karamitros; Address: Bioinformatics and Applied Genomics Unit, Department of Microbiology, Hellenic Pasteur Institute, Vasilissis Sofias 127, 11521 Athens, Greece; Institutional.

## Abstract

**Background & Aims:** Hepatitis B virus (HBV) DNA integration into the host genome contributes to viral persistence and hepatocellular carcinoma. We sought to determine the timing, extent, and genomic context of HBV integrations across four experimental models, including mouse-passaged primary human hepatocytes (mpPHHs).

**Methods:** HepG2-NTCP cells and de novo infected mpPHHs were used to assess early integration dynamics, while pre-infected mpPHHs were used to characterize later-stage patterns. HepDE19 cells were used to evaluate how viral load influences integration burden in the Tet-off system. Target enrichment and Nanopore long-read sequencing were performed across 57 samples (triplicates per condition). Integration dynamics were analyzed over time, under Myrcludex B treatment, and across different viral loads. Comprehensive genomic annotation and statistical analyses assessed the recurrence of integrations across time points, chromosomal distribution, and enrichment within functional genomic elements.

**Results:** Most integrations were detected within 72 hours, with early events still detected at later time points. mpPHHs exhibited the highest integration burden and the highest recurrence across time points, approaching levels reported in patient liver biopsies. Under the conditions tested, integration frequency was not associated with viral load and was not significantly affected by post-entry inhibition with Myrcludex B. Integrations were enriched in CpG islands, regulatory elements, and transcriptionally active loci, including genes involved in nucleotide metabolism.

**Conclusions:** In the models examined, HBV integrations were established early and were still detected at later time points, whereas integration frequency was not explained by viral load under the conditions tested. mpPHHs offer a primary human hepatocyte model that provides insight into how early integration may relate to long-term persistence and disease progression.

**Impact and implications:** This study characterizes HBV integration dynamics in mouse-passaged primary human hepatocytes (mpPHHs), both de novo infected and pre-infected, and compares them directly with hepatoma cell lines. We show that most integrations are detectable within 72 hours of infection and are still detectable at later time points, and that they are enriched in CpG islands, regulatory elements, and genes involved in nucleotide metabolism. These findings are important for researchers studying viral persistence, oncogenic transformation, and host-virus interactions, as well as for clinicians exploring early antiviral strategies. By outlining the timing, genomic context, and model-specific dynamics of HBV integration, this work informs therapeutic approaches to prevent long-term persistence and early oncogenic changes in hepatocytes.

**Graphical abstract:** 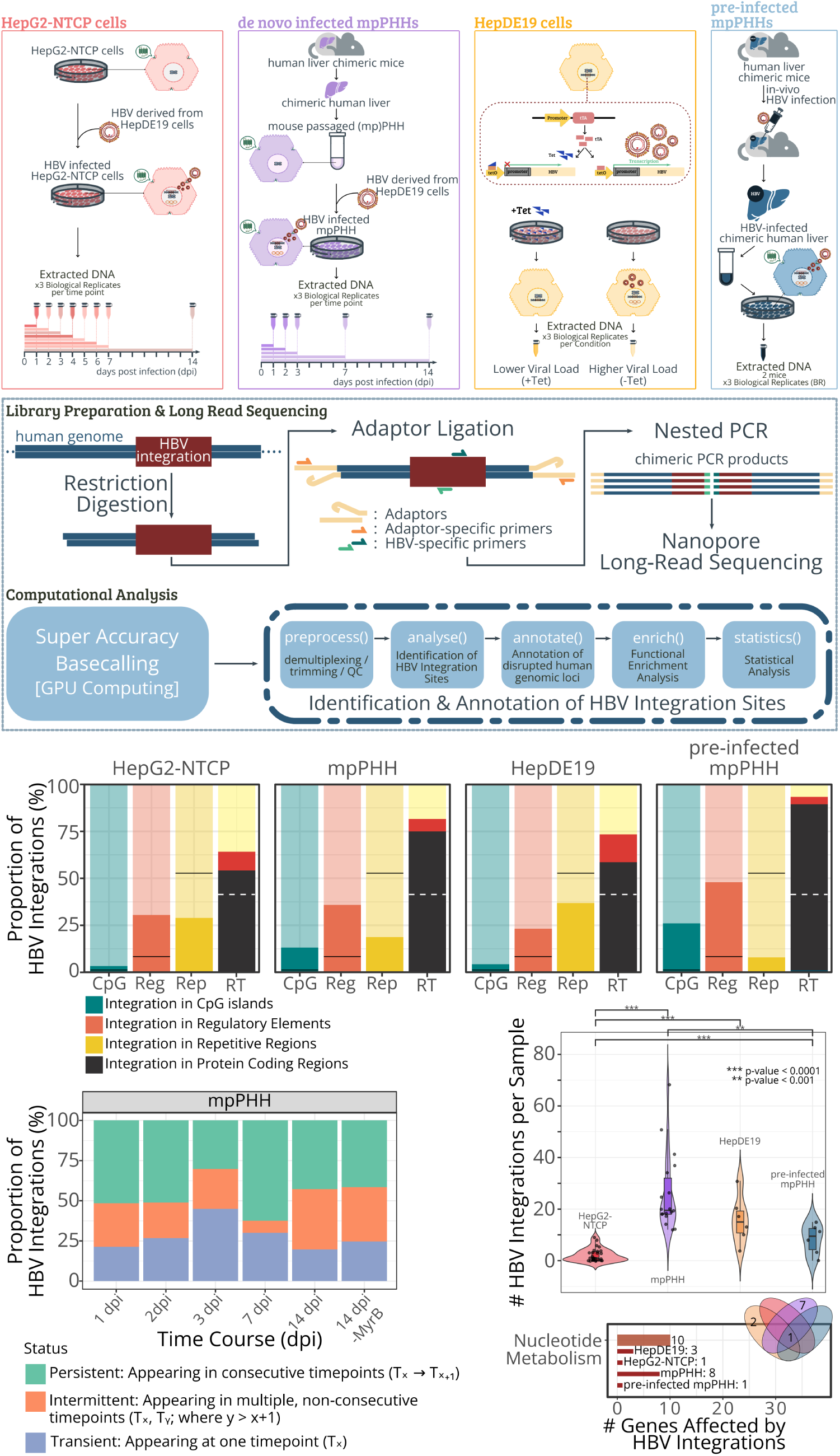

**Highlights:**

- HBV integrations occur within 72 h and persist long-term.
- mpPHHs closely model HBV integration patterns seen in patient biopsies.
- HBV integration frequency is not associated with viral load under the tested conditions.
- Integrations are enriched in genes linked to nucleotide metabolism.
- Integrations are enriched at CpG islands, regulatory elements, and active chromatin regions.

## Introduction

Hepatitis B virus (HBV; family *Hepadnaviridae*) remains a major global health challenge. Despite effective vaccination, approximately 254 million individuals were living with chronic infection in 2022, resulting in 1.1 million deaths primarily from complications of cirrhosis and hepatocellular carcinoma (HCC) [1]. Chronic hepatitis B (CHB) is the leading cause of liver cancer, accounting for nearly 60% of HCC cases [2] and increasing HCC risk up to 100-fold [3]. HCC is the fifth most common cancer worldwide and the third leading cause of cancer-related mortality, resulting in approximately 830,000 deaths annually [4]. HBV DNA integration into the host genome is a key mechanism linking viral persistence to hepatocarcinogenesis [1], identified in over 85% of HBV-associated liver tumors [5].

While HBV integration is a hallmark of HBV-related HCC, the timing and context of integration events remain poorly understood. Studies in hepatoma cell lines and animal models suggest that integrations occur early after initial infection [6–11]. However, validating this in humans is challenging due to the lack of liver tissue from acute or early chronic phases, and with invasive liver biopsies in asymptomatic individuals raising ethical concerns, they are therefore rarely performed.

These limitations have driven the development of more physiologically relevant hepatocyte models. Mouse-passaged primary human hepatocytes (mpPHHs) represent a significant advancement, supporting the complete HBV life cycle while overcoming the limited survival and donor variability of traditional primary hepatocyte cultures [12]. This system provides a reliable source of high-quality human hepatocytes well suited to studying viral dynamics under controlled conditions.

The relationship between viral replication and integration burden has important implications for patient risk stratification. Viral load is a key parameter for staging CHB and monitoring treatment, and higher viral loads have been associated with immune exhaustion and increased oncogenic potential [13]. However, the occurrence of HBV integrations under high versus low viremia remains controversial. Some studies report significant integration frequency even in patients with low viremia [14], while others describe correlations between integration and serum HBsAg titers or HBV DNA levels [15,16]. These discrepancies highlight the need for controlled experimental models to clarify the direct relationship between viral replication and integration.

To address these questions, we employed a target-enrichment protocol coupled with long-read Nanopore sequencing across four complementary experimental models. HepDE19 cells, operating on a Tet-off system, were used to examine the impact of viral load. HepG2-NTCP cells and *de novo* infected mpPHHs were used to investigate integration dynamics over time, with and without the entry inhibitor Myrcludex B (MyrB; bulevirtide, BLV). Pre-infected mpPHHs, where infection was established *in vivo*, were analyzed to characterize integration patterns at later stages. This study directly compares these models for HBV integration analysis. Our findings provide new insights into when integrations are established, how they relate to viral load, and their enrichment within specific genomic regions, offering important perspectives on the role of early integration events in HBV-related carcinogenesis.

Taken together, prior studies have established that HBV integrations occur early after infection [6,8,10,11], that viral breakpoints concentrate near the 3′ end of HBx and the DR1/DR2 region [6,10], and that integration landscapes in patient livers involve recurrent genes and oncogenic hotspots [5,9,14,15,27,36,39]. What remains less clear is how integration burden and genomic distribution are shaped across models and time points, and how in vitro models recapitulate patient livers. This study addresses these points by tracking integrations from 1 dpi onward in four models, including de novo and pre-infected mpPHHs, within a single analytical framework (Table S1).

## Materials and Methods

### 2.1 Experimental models and HBV infection

Four experimental models were used: HepDE19 cells, which carry a tetracycline-regulated (Tet-off) HBV expression system [19]; HepG2-NTCP cells [20]; de novo infected mouse-passaged primary human hepatocytes (mpPHHs) [12]; and pre-infected mpPHHs [18]. In brief, mpPHHs were isolated from highly humanized Fah-/- NOD Rag1-/- Il2rgnull (FNRG) mice [12,17]; pre-infected mpPHHs were obtained from FNRG mice infected with HBV in vivo [18]. HepG2-NTCP cells and de novo infected mpPHHs were infected with HBV at 50 and 300 genome equivalents (GEQ) per cell, respectively, and Myrcludex B was added from 1 dpi onward. Detailed descriptions of mouse humanization, mpPHH isolation, cell culture, HBV production and infection are provided in the Supplementary Methods.

### 2.2 DNA Extraction and Quality Control

DNA was extracted using the QuickExtract™ DNA Extraction Solution (Cat.No.:QE0905T, QE09050; Lucigen), followed by cleaning and concentration of the DNA samples via ethanol precipitation. DNA quantity and quality were assessed via a Qubit 4.0 fluorometer and a dsDNA High Sensitivity Assay kit (Cat.No.:Q32851; ThermoFisher) and via a NanoDrop spectrophotometer (ThermoFisher).

### 2.3 HBV integrations identification and genomic characterization

Target enrichment sequencing, HBV integration calling, and genomic annotation were performed as described in Supplementary Methods. In brief, genomic DNA was digested with HindIII-HF and ligated to compatible adaptors. Virus-host junctions were enriched via a nested long-PCR using optimized pan-genotype primers. The resulting chimeric products were sequenced on the Oxford Nanopore Technologies (ONT) MinION platform. Raw signals were basecalled with the DORADO Super Accuracy model. Following demultiplexing and adapter/primer trimming, reads were aligned to the hg38 and HBV reference genomes. Chimeric reads were identified via CIGAR string analysis, clustered by human genomic location, and filtered based on read count and alignment length. A junction was retained when supported by at least three chimeric reads and a negative-control-based background model at a 1% false-discovery rate, as described in Supplementary Methods. High-confidence integration sites were assembled, and supporting reads spanned the human genome. HBV genome junctions were manually verified using IGV. Finally, disrupted human genomic loci were annotated in R v4.3.2 using a curated combination of public databases as detailed in Supplementary Methods. Throughout this manuscript, “disrupted” is used operationally to indicate that an integration was annotated within a transcriptionally active genomic locus or its regulatory region and does not imply demonstrated truncation, altered expression or loss of protein function. A complete list of individual integration sites, with chromosomal coordinates, HBV breakpoints and supporting read counts, is provided in Supplementary Table S4.

### 2.4 Functional enrichment and pathway annotation

Functional enrichment analyses were performed to characterize the biological processes affected by HBV integrations. Genes disrupted by HBV integration events across all experimental models were used as input for over-representation analysis. Gene Ontology (GO) enrichment was conducted in R (v4.3.2) using the clusterProfiler library [21,22], with gene identifiers mapped to Entrez IDs via org.Hs.eg.db library [23]. Enrichment was assessed across all three GO domains (Biological Process, Molecular Function, and Cellular Component) using the Benjamini-Hochberg false discovery rate (FDR) correction for multiple testing, with q<0.05 considered significant; adjusted values for every term are provided in Supplementary Data 2. For each enriched GO term, enrichment metrics were derived, including the rich factor and fold enrichment (FE) [21].

To assess experimental model-specific functional patterns, GO overrepresentation analysis was additionally performed in a comparative framework using compareCluster [21,22], with the experimental model serving as the clustering variable. This approach enabled direct comparison of enriched biological processes across all models under identical statistical settings.

Enriched GO terms were grouped into higher-order metabolic categories through a combination of systematic pattern matching and exhaustive manual curation. Regular expression-based pattern matching was applied to GO term names and descriptions to ensure consistent classification, followed by manual review. For each metabolic category, the average FE across associated GO terms was calculated. All plots were generated using ggplot2 [24]. Network-based representations were visualized using Cytoscape v.3.10.3 [25].

### 2.5 Statistical Analysis

All statistical analyses were performed in R (v4.3.2) [26]. Descriptive statistics are reported as the mean number of HBV integrations per sample and per 10⁵ cells for each experimental condition. Integration counts per liver were derived as previously described [27].

Each HepG2-NTCP and HepDE19 condition comprised three independent infections. Each de novo mpPHH condition comprised hepatocytes isolated from a single humanized mouse and cultured in three wells, and infection was performed in each of the wells; pre-infected mpPHH were obtained from two humanized mice, with three wells per mouse. Integration counts were compared at the level of individual samples.

The number of hepatocyte equivalents analysed in each sample was calculated from the amount of DNA used for library preparation, which was held constant at 500 ng per sample (equimolar amounts of hepatocyte DNA), and from the DNA content of a diploid human hepatocyte (6.67 pg), corresponding to approximately 7.5 × 10⁴ cell equivalents per sample. Integration counts were expressed per 10⁵ such cell equivalents (hereafter “cells”).

To assess the temporal stability of HBV integration events across the time courses, integrations detected in a single condition were classified as unique, those detected across multiple consecutive conditions as persistent, and those detected at multiple non-consecutive conditions as intermittent. These categories describe detection across sampled time points and do not by themselves establish clonal persistence of the same integration-bearing cell - especially given that mpPHH do not proliferate [12].

To model temporal changes in HBV integration burden, negative binomial (NB) generalized linear models were applied to account for overdispersion in integration count data.

Integration counts per sample were modeled as a function of time point, experimental model, and MyrB treatment, with interaction terms included where appropriate. Effect sizes are reported as incidence rate ratios (IRRs) with 95% confidence intervals (95%CI).

For HepDE19 cells, differences in integration burden between experimental conditions corresponding to lower and higher viral loads were assessed using both frequentist and Bayesian NB models. The MASS [28] and rstanarm [29,30] libraries were used.

Comparisons of HBV integration frequency across experimental models were performed using NB regression, followed by Tukey-adjusted post hoc pairwise comparisons to account for multiple testing, via the multcomp R library [31].

To evaluate whether HBV integrations preferentially occur within specific genomic features, observed integration frequencies within CpG islands, regulatory elements, repetitive regions, and genomic loci categories were compared against genome-wide expectations. Expected background frequencies were calculated based on the proportion of the genome occupied by each feature, using merged genomic intervals to avoid double-counting, as implemented in BEDtools v.2.30.0 [32]. Statistical significance was assessed using chi-square goodness-of-fit tests, with preference or depletion inferred from deviations from expected counts. Within each feature family, p values were adjusted for multiple testing across all strata using the Benjamini-Hochberg method (Supplementary Table S5). These analyses were performed (1) globally, (2) per experimental model, and (3) per condition tested.

Chromosomal distribution of HBV integrations was assessed using binomial tests, with expected integration probabilities proportional to chromosome length. Analyses were performed on the full genome and were stratified by karyotype (46,XX and 46,XY), with p-values adjusted for multiple comparisons using the Benjamini-Hochberg method.

Chromosomes exhibiting significantly higher or lower integration frequencies than expected were classified as preferential or depleted, respectively, as previously described [33]; effect sizes, 95% confidence intervals and adjusted p values for each chromosome are provided in Supplementary Table S5.

All plots were generated using the ggplot2 library [24].

### 2.6 Public transcriptome comparison

Public transcriptome comparisons – single-cell RNA-seq of chronic hepatitis B liver biopsies (GSE264335 [35]) and healthy-donor livers (GSE115469), and bulk RNA-seq across the chronic hepatitis B phases (GSE230397 [43]) – were processed with Seurat [42] and limma as described in the Supplementary Methods.

### 2.7 Ethics statement

This study was approved by the Bioethics Committee of the Medical School of the National and Kapodistrian University of Athens (Approval No. 578/20.01.2022). All procedures involving animals were approved by the Institutional Animal Care and Use Committees at Weill Cornell Medicine under protocol 2015-0031. The study was exempt from informed consent under Category 4 because it did not involve human specimens.

## Results

### 3.1 HBV integrations emerge early (1dpi), peak at 3dpi, and remain detectable

HBV integrations were first detected at 1 day post-infection (dpi) in both HepG2-NTCP cells and mpPHHs, reaching peak levels at 3dpi (IRR=2.34, 95%CI:1.15-4.78, p<0.05; Fig.1A,C, Supplementary Table S5). mpPHHs accumulated significantly more HBV integrations than HepG2-NTCP cells (IRR=7.16, 95%CI:4.56-11.49, p<0.05; Fig.1B,C, Table 1, Supplementary Table S5), and a higher proportion of their integrations were detected at consecutive time points. To describe detection across time points, we classified events as persistent (detected across consecutive time points), intermittent (detected at multiple non-consecutive time points), or unique (detected at a single time point only). In mpPHHs, 43.67% of integrations were persistent, and 26.27% were intermittent. In contrast, HepG2-NTCP cells showed only 20.00% persistent integrations, with 44.00% single-time-point events. The complete per-site list is provided in Supplementary Table S4. On the viral side, the captured intervals varied in length (median 119 bp; range 43-524 bp) and mapped almost exclusively to the primer-binding region of HBx (nt 1373-1804), overlapping the HBx open reading frame in 99.0% of integrations (median 25.4% of the ORF captured; (Supplementary Table S5)). These intervals reflect the primer design and cannot establish the length, content or coding capacity of the integrated viral sequence.

**Figure 1:**
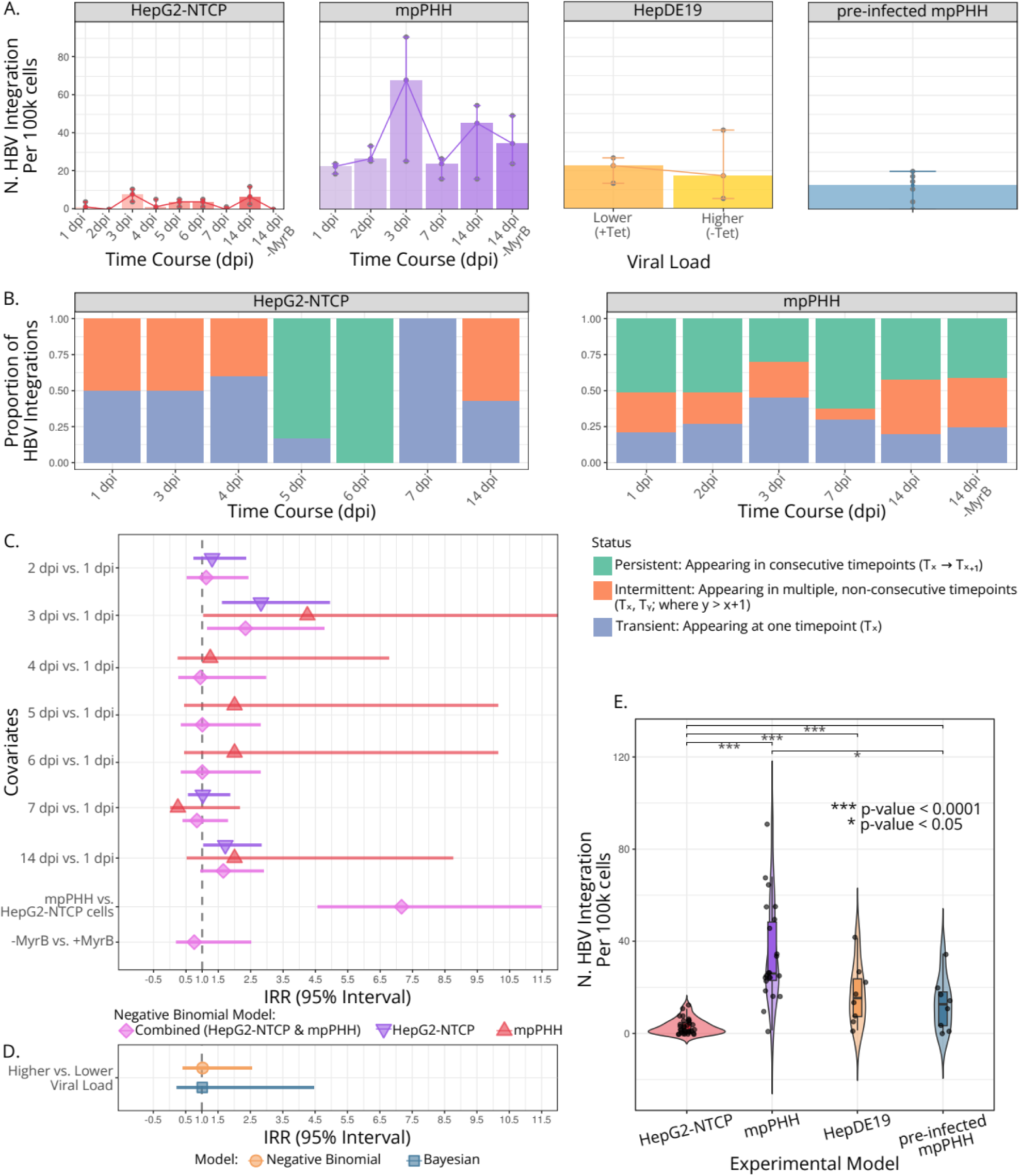
Quantification and modeling of HBV integration frequency across experimental models. (A) Number of HBV integrations per experimental model and condition, expressed per sample and per 10⁵ cells. (B) Classification of HBV integrations in HepG2-NTCP and mpPHH time-course experiments according to their temporal persistence. Integrations were categorized as persistent (detected in consecutive time points), intermittent (detected in multiple non-consecutive time points), or transient (detected at a single time point). (C) Negative binomial regression models assessing the effects of time, MyrB treatment, and experimental model on integration counts. (D) Negative binomial and Bayesian models of HBV integration counts in HepDE19 cells, evaluating the effect of viral load (higher vs. lower). Error bars represent 95% confidence (NB)/credible (Bayesian) intervals. (E) Comparison of HBV integration frequencies across experimental models using NB regression and Tukey post-hoc testing to assess pairwise differences in integrations per 10⁵ cells; all samples were normalised to the same DNA input and cell-equivalent conversion.

**Table 1:**
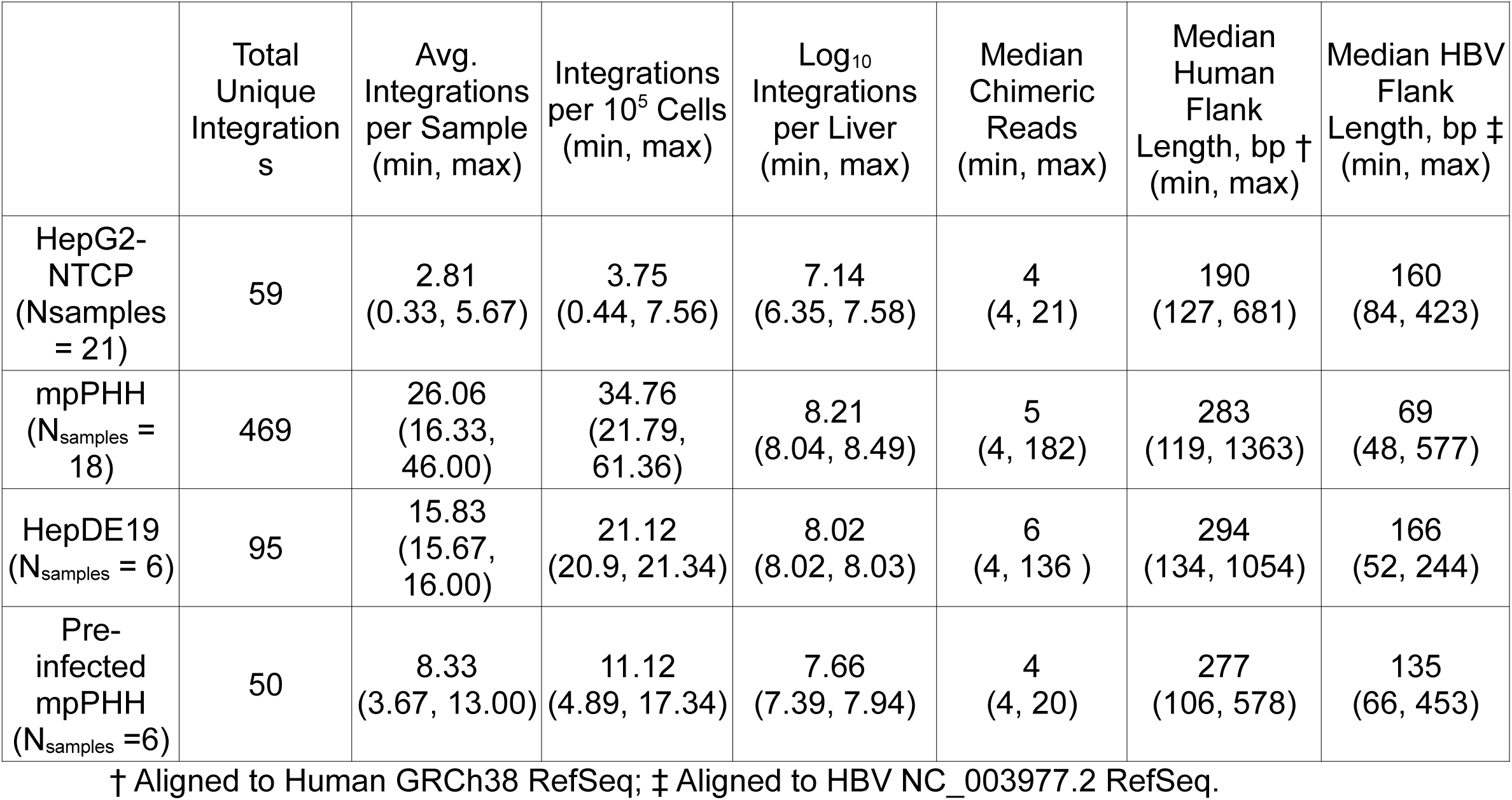
High-throughput sequencing metrics and normalized HBV integration frequencies across experimental models. Unique virus-host genomic junctions were identified across independent samples (N). Flanking sequence lengths are reported as median values with corresponding minimum and maximum ranges captured during target enrichment sequencing; human fragments were aligned to the GRCh38 RefSeq and HBV fragments were aligned to the NC_003977.2 RefSeq. Integration frequencies are expressed as raw averages per sample, rates normalised to the number of hepatocyte equivalents analysed (per 10⁵ cells, derived from the mass of DNA per sample; Methods), and total burdens per liver. Data ranges indicate (min, max) values across replicates. Median chimeric reads are reported per integration, and all calls required at least three supporting chimeric reads (Methods). For HepG2-NTCP, N denotes the 21 samples from the seven conditions in which integrations were detected; six samples from two conditions with no detected integrations (2 dpi with MyrB and 14 dpi without MyrB) contribute zero to the total unique integrations and were retained in the model-based analyses.

### 3.2 Post-infection Myrcludex B does not reduce HBV integration frequency under the tested schedule

Since MyrB is used clinically to treat established infection rather than as pre-exposure prophylaxis, we administered it from 1 dpi onward, after viral entry, to model the clinically relevant post-infection setting. Under this schedule, MyrB had no significant effect on HBV integration frequency in either HepG2-NTCP cells or mpPHHs (IRR=0.75, 95%CI:0.19-2.52, p=0.666). These results indicate that entry inhibition started after infection does not significantly reduce integration frequency under the conditions tested; they do not address whether blockade before inoculation would prevent integration (Fig.1C, Supplementary Table S5).

### 3.3 HBV integration burden is not associated with viral load in the HepDE19 Tet-off model

Using HepDE19 cells under a Tet-off promoter, we observed no significant difference in the number of integrations between low (+tet) and high (-tet) viral load conditions (IRR=1.02, 95%CI:0.41-2.53, p=0.963, Fig.1D, Supplementary Table S5).

### 3.4 Comparison of HBV Integration Frequencies Across Experimental Models

Integration frequency varied significantly across models (Fig.1E, Table 1). HepG2-NTCP cells exhibited the lowest integration burden, significantly lower than that of all other models (p<0.05 for all comparisons). The number of unique integrations detected in HepDE19 cells did not differ significantly from either de novo infected mpPHHs or pre-infected mpPHHs, whilst de novo infected mpPHHs showed a modest but significant (p<0.05) increase in integrations compared to pre-infected mpPHHs. Given that HepDE19 cells carry the HBV integrations in 100% of the population and pre-infected mpPHHs represent a uniformly infected model, the comparable or elevated integration diversity in de novo infected mpPHHs is consistent with a high density of multiple unique integration events per individual infected cell, a finding that warrants further investigation utilizing single-cell approaches.

### 3.5 HBV integrations are enriched within CpG islands and regulatory elements

HBV integrations were significantly enriched in CpG islands and regulatory elements relative to a random genomic distribution (p<0.05 for both comparisons; Fig.2A-E). CpG island enrichment was most pronounced in mpPHHs: 13.2% of integrations in de novo infected mpPHHs and 26% in pre-infected mpPHHs occurred within CpG islands, compared to 0.8% expected by chance (Fig.2B, Supplementary Table S5). Similarly, integrations were enriched within regulatory elements across all models, with the strongest enrichment in de novo-infected mpPHHs (35.8%) and pre-infected mpPHHs (48%), compared with 8.33% expected (Fig.2B, Supplementary Table S5).

**Figure 2:**
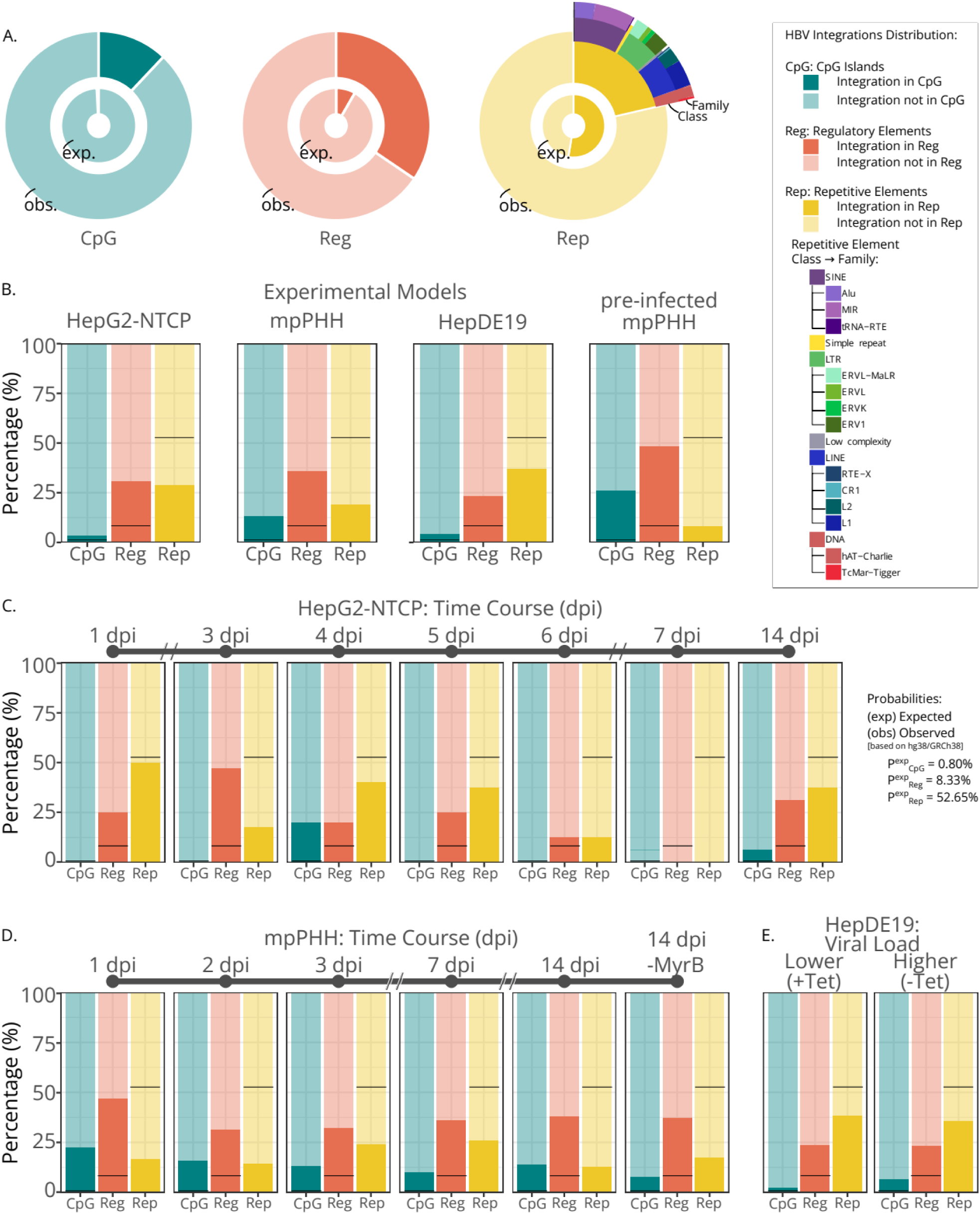
Distribution of HBV integrations in CpG islands, regulatory elements, and repetitive elements of the human genome. (A) Across all samples. (B) Per experimental model. (C) Across conditions in HepG2-NTCP cells. (D) Across conditions in mpPHHs. (E) Across conditions in HepDE19 cells.

### 3.6 HBV integrations are not enriched in repetitive elements

HBV integrations were not enriched in repetitive regions in any cell line or experimental condition. However, the proportion of integrations within these regions was lower in mpPHHs and pre-infected mpPHHs (19.1% and 10.4%, respectively) compared to HepDE19 and HepG2-NTCP cells (37.3% and 30%, respectively; Fig.2A-E, Supplementary Table S5).

### 3.7 HBV integrations are enriched in protein-coding regions

HBV integrations were significantly enriched in protein-coding regions across all models (Fig.3B-F). Overall, 72.7% of integrations occurred within protein-coding sequences, compared to 42.2% expected by chance (p<0.05; Fig.3B). This enrichment was most pronounced in pre-infected mpPHHs (88.0%) and de novo infected mpPHHs (75.7%; Fig.3C,E; Supplementary Table S5). In both HepG2-NTCP and mpPHH time-course experiments, the proportion of integrations in protein-coding regions varied over time (75.0% in HepG2-NTCP and 81.6% in mpPHHs at 1dpi; Fig.3C-E; Supplementary Table S5). Because culture time itself alters the hepatocyte transcriptome and the number of events at each time point is small, this pattern is descriptive; the data cannot separate preferential integration into expressed genes from selection of integration-bearing cells.

**Figure 3:**
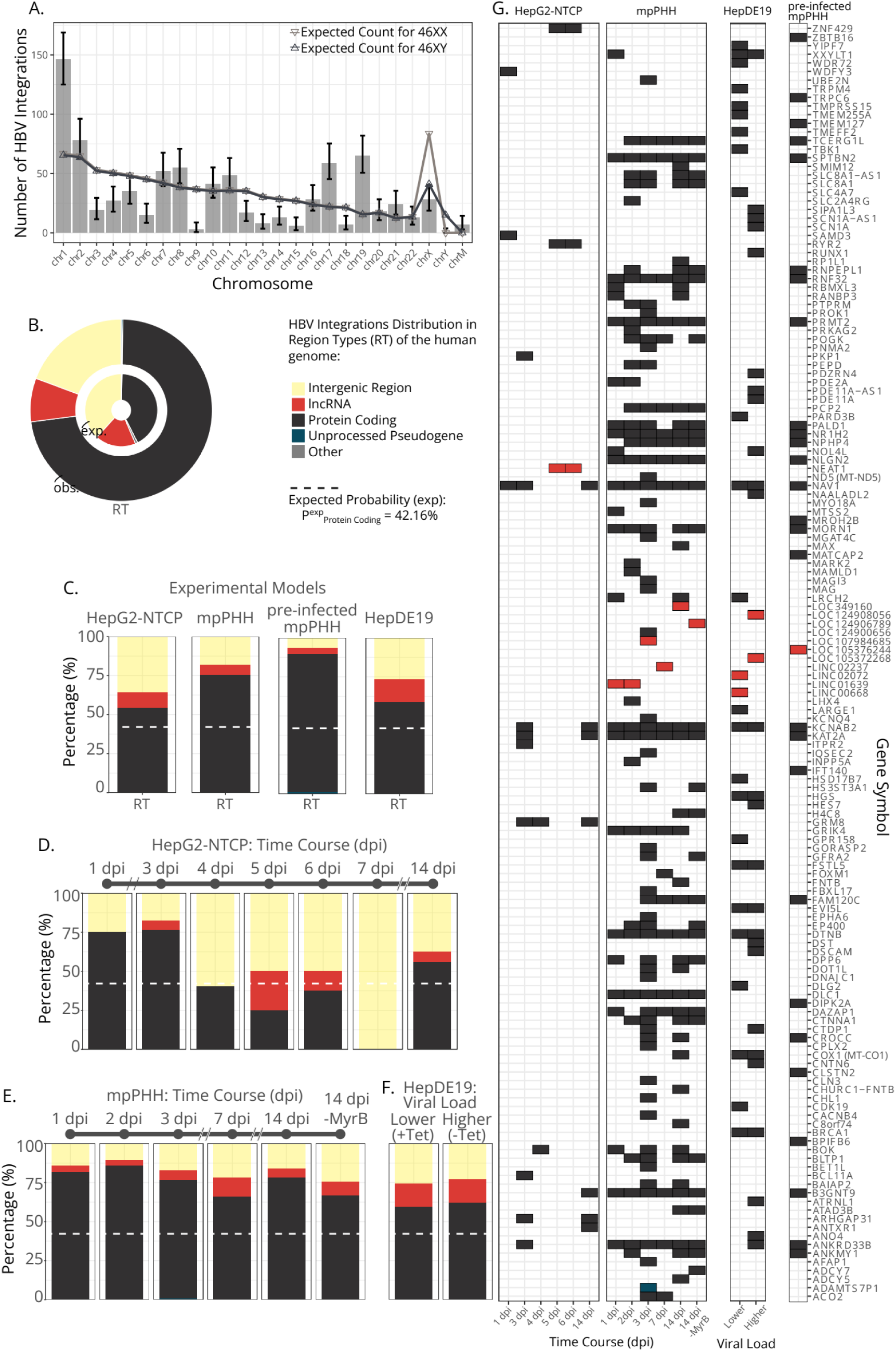
Distribution of HBV integrations across human genomic regions. (A) Chromosomal distribution of HBV integration events. Overlaid lines indicate the expected number of integrations under a binomial model assuming a random distribution proportional to chromosome length. Light and dark grey lines correspond to expected values for 46,XY and 46,XX karyotypes, respectively. Shaded intervals denote 95% CIs. Because the pooled panel includes the aneuploid cell lines, the diploid expectation curves are shown for reference, and the formal per-model tests are reported in Supplementary Table S5. (B) Genomic distribution of HBV integrations across all samples. (C) Genomic distribution of HBV integrations stratified by experimental model. (D) Genomic distribution of HBV integrations across conditions tested in HepG2-NTCP cells. (E) Genomic distribution of HBV integrations across conditions tested in mpPHHs. (F) Genomic distribution of HBV integrations across conditions tested in HepDE19 cells. (G) Genes disrupted by HBV integrations across all experimental models and experimental conditions.

Across all experimental models, hotspots of HBV integrations were identified. Binomial tests revealed significant deviations between the observed and the expected (length-normalized) number of integrations per chromosome, with several chromosomes exhibiting clear enrichment for HBV insertions (Fig.3A). These tests assume a diploid karyotype; because HepG2-NTCP and HepDE19 are aneuploid, chromosome-level departures should be interpreted with this limitation in mind. The overall departures were driven by the diploid primary hepatocyte models, which contributed 519 of the 673 integrations (77%); the 46,XX/46,XY-stratified expectations remain appropriate for these models, and no chromosome-level claim in this section rests on the aneuploid cell lines. This bias was driven by recurrently targeted genes within these chromosomes. Analysis of the affected genomic regions revealed that a total of 148 genes were disrupted by HBV integration across all models (Fig.3G). Specifically, HBV integrations were detected in 17 genes in HepG2-NTCP cells, 91 in mpPHHs, 45 in HepDE19 cells, and 28 in pre-infected mpPHHs. Notably, 18 of the 28 disrupted genes identified in pre-infected mpPHHs were also affected in the de novo mpPHH model, a finding warranting further exploration (Supplementary Table S6). Furthermore, HepG2-NTCP cells harbor markedly fewer disrupted genes compared to mpPHHs and pre-infected mpPHHs, highlighting the higher integration burden observed in primary hepatocytes relative to hepatoma-derived cell lines (Fig.3G).

Three genes - NAV1, KCNAB2, and ANKRD33B - were disrupted across all four experimental models and in multiple conditions (Fig.3G). Additionally, KAT2A and B3GNT9 were disrupted in all models except HepDE19, while thirteen further genes (NLGN2, NR1H2, SPTBN2, MORN1, PALD1, PRMT2, RNF32, NPHP4, TCERG1L, FAM120C, ANKMY1, RNPEPL1, CROCC) were consistently disrupted in both the *de novo* and pre-infected mpPHH models.

In mpPHHs, the integration landscape showed substantial recurrence across time points. Twelve genes (ANKRD33B, B3GNT9, DLC1, DTNB, KAT2A, KCNAB2, NAV1, NLGN2, NR1H2, PRMT2, RNF32, SPTBN2) were detected to have HBV integrations in all sampled conditions from 1 to 14dpi, while three genes (PCP2, TCERG1L, NPHP4) were detected to have HBV integrations from 2 to 14dpi. GRIK4 was detected in all conditions except the 14-dpi sample without MyrB, although this may represent a stochastic event.

Interestingly, in mpPHHs, 74.6% of integrations detected at 14dpi were also detected within the first 72 hours of infection: 41.2% at 1dpi, 21.6% at 2dpi, and 11.8% at 3dpi. The remaining 25.5% were first detected at 14dpi, consistent with some ongoing integration later in infection. These results suggest that early-detected integration events predominate numerically and are more frequently detected again at later time points.

### 3.8 HBV integrations occur in genes associated with hepatocyte metabolism

Functional enrichment analysis revealed that genes containing HBV integrations were significantly enriched for metabolic pathways across all models. In total, 37 metabolically relevant genes contained integrations (average FE=3.91), with the strongest enrichment in mpPHHs (FE=6.07; Fig.4A). These enrichment results should be considered exploratory and hypothesis-generating, and integration within a gene does not by itself demonstrate functional disruption.

**Figure 4:**
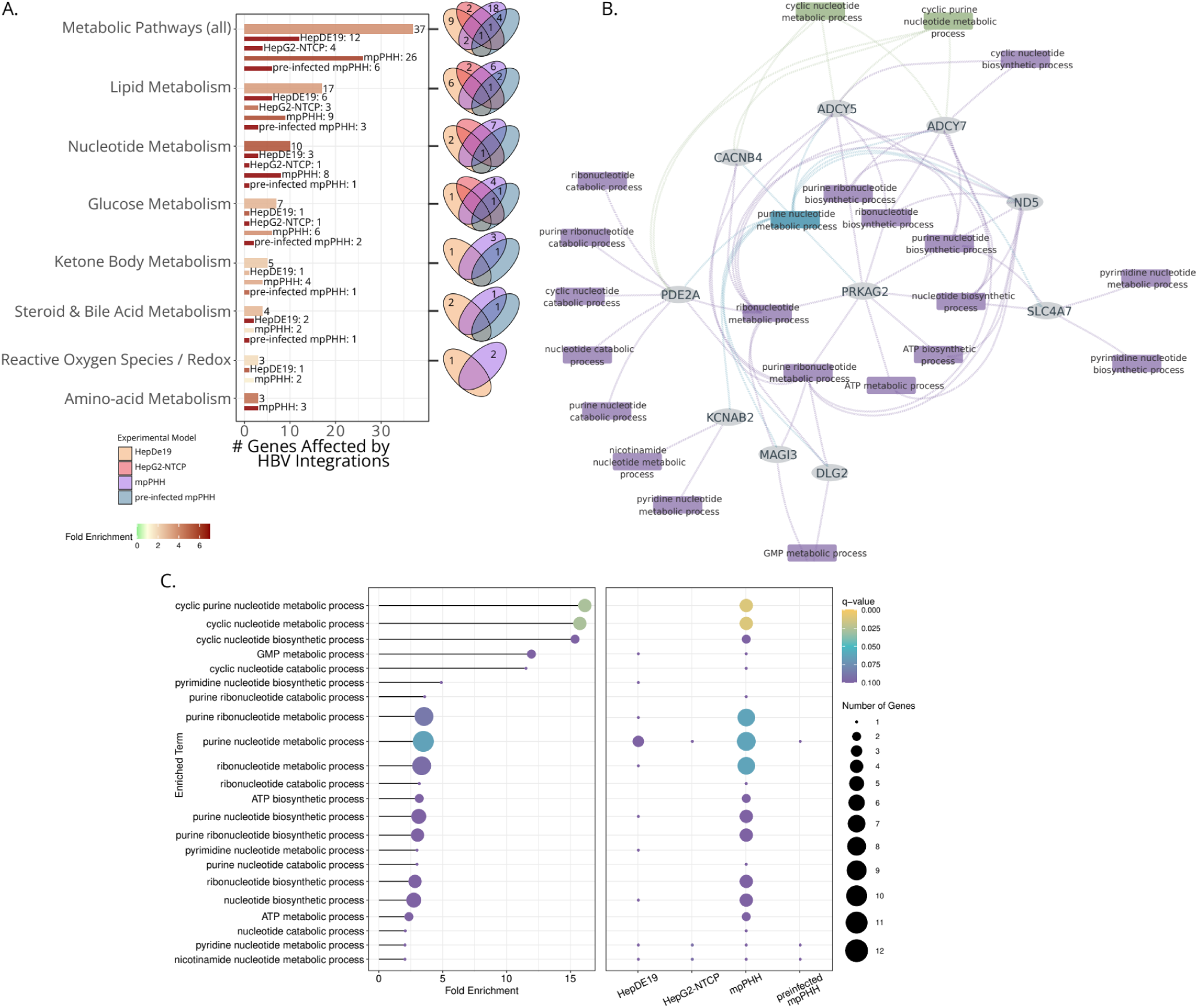
Functional annotation of HBV integration-disrupted genes involved in metabolic processes. (A) Number of genes disrupted by HBV integrations and associated with metabolic pathways. Bar plots show the total number of disrupted genes and stratification by experimental model. Venn diagrams illustrate shared and unique genes between models. Bars are colored according to the average fold enrichment of GO categories corresponding to enriched metabolic processes. (B) Pathway-level representation of genes and GO terms involved in nucleotide metabolism. Processes are colored by q-value derived from the over-representation analysis across all identified HBV integrations. (C) GO terms enriched among genes disrupted by HBV integrations. (Left panel) lollipop plot summarizing the concatenated enrichment analysis across all experimental models. (Right panel) cell line-specific enrichment analyses.

A substantial proportion of these genes (17 genes) were associated with lipid metabolism (average FE=3.60). Among them, *KAT2A* was disrupted in *de novo* infected mpPHHs, pre-infected mpPHHs, and HepG2-NTCP cells. In mpPHHs, *KAT2A* was disrupted under all experimental conditions, whereas in HepG2-NTCP cells, it was detected at 3dpi and 14dpi.

Additionally, *SPTBN2* and *NR1H2* were disrupted in both *de novo* and pre-infected mpPHH models.

Nucleotide metabolism was prominently affected, with 10 genes disrupted in this category (average FE=5.55). These included 3 genes in HepDE19, 1 in HepG2-NTCP, 8 in mpPHHs, and 1 in pre-infected mpPHHs. Notably, *KCNAB2* - a gene implicated in purine, pyridine, and nicotinamide nucleotide metabolic processes - was disrupted across all models and conditions, representing a recurrent central hit in nucleotide metabolism (Fig.4B). Overrepresentation analysis identified several enriched biological processes, including purine ribonucleotide metabolic process (FE=3.53) and ribonucleotide metabolic process (FE=3.35), each involving 8 disrupted genes (*DLG2*, *PDE2A*, *PRKAG2*, *CACNB4*, *MAGI3*, *ND5*, *ADCY5*, *ADCY7*). Additionally, cyclic purine nucleotide metabolic process and cyclic nucleotide metabolic process were significantly enriched (q<0.05; Fig.4C), each with 4 disrupted genes (*PDE2A*, *CACNB4*, *ADCY5*, *ADCY7*). Across models, disruptions within nucleotide metabolism were most pronounced in mpPHHs, which primarily drove the significant enrichment results, although all models showed evidence of metabolic rewiring - largely due to the repeated disruption of KCNAB2 (Suppl.File 2).

HBV integrations also targeted genes involved in glucose metabolism, with 7 disrupted genes (*TRPM4*, *ADCY5*, *NLGN2*, *KAT2A*, *PRKAG2*, *BAIAP2*, *MAX*). These disruptions were most frequent in mpPHHs. Among these, *KAT2A* was disrupted across all mpPHH conditions, in pre-infected mpPHHs, and in HepG2-NTCP at 3dpi and 14dpi. *NLGN2* was consistently detected in all mpPHH conditions and in pre-infected mpPHHs. *NLGN2* participates in multiple insulin-related processes, including regulation of insulin secretion (FE=2.93), insulin metabolic process (FE=10.08), positive regulation of insulin secretion (FE=3.84), and insulin secretion (FE=2.43). *KAT2A* was also implicated in gluconeogenesis (FE=1.79) (Suppl.File 2).

Five genes were linked to ketone body metabolism: three detected in mpPHHs (*PRKAG2*, *CLN3*, *ADCY5*), one in HepDE19 (*BRCA1*), and one (*NR1H2*) in both *de novo* and pre-infected mpPHHs. These genes were enriched for processes related to cellular ketone metabolism and its regulation (FE=4.48).

In steroid and bile acid metabolism, four genes were affected: *HSD17B7* and *BRCA1* in HepDE19, *PRKAG2* in mpPHHs, and PRMT2 in both *de novo* and pre-infected mpPHHs. These genes participate in multiple steroid biosynthetic and metabolic pathways (Suppl.File 2).

Finally, three genes associated with reactive oxygen species (ROS) / redox regulation were disrupted: *ND5*, involved in cellular responses to ROS; and *FOXM1* (mpPHHs) and BRCA1 (HepDE19), both implicated in the regulation of ROS metabolic processes (FE=2.19).

In amino acid metabolism, three genes (*PEPD*, *CLN3*, *CACNB4*) were disrupted exclusively in mpPHHs (Suppl.File 2).

### 3.9 Recurrently affected genes respond to HBV infection in public transcriptomes

In single-cell data from treatment-naïve chronic hepatitis B liver biopsies (GSE264335 [35]), the recurrently affected genes were expressed in a small fraction of hepatocytes; for example, KCNAB2 and ADCY7 were detected in 11.2% and 11.0% of hepatocytes, respectively (Supplementary Table S3). At bulk resolution, RNA-seq of 78 liver biopsies across the chronic hepatitis B phases (GSE230397 [43]: 9 healthy controls, 15 immune-tolerant, 15 HBeAg-positive immune-active, 23 inactive carriers and 16 HBeAg-negative hepatitis cases) showed no differential expression of the recurrent genes in the earlier phases; in HBeAg-negative hepatitis, the most inflammatory phase, five recurrent genes (KCNAB2, ANKMY1, DTNB, ADCY7 and CLN3) showed nominal upregulation relative to healthy livers (log2FC 0.5-1.1; nominal p<0.01, not significant after genome-wide multiple-testing correction). In pseudobulk comparisons of hepatocytes, ten of the recurrent genes differed between CHB-biopsy and healthy-donor livers (KCNAB2 +4.2, ADCY7 +4.1, CROCC +3.8, DLG2 +3.8, MAGI3 +2.8, DTNB +2.2, MAX +2.1; TRPM4 −2.0, SPTBN2 −2.0, CLN3 −4.6 log2FC; Supplementary Table S8). Part of the expression pattern observed in infected tissue could in principle reflect the integrations themselves; for example, viral promoter or enhancer sequences introduced at integration sites. Establishing whether integration directly alters the expression of the genes it disrupts is an important question for future functional studies and lies beyond the scope of the present work.

## Discussion

### 4.1 Methodological Considerations and Technical Advances

A key strength of this study is the integrated experimental and computational framework developed for high-resolution mapping of HBV integrations. Our multiplexed long-PCR target-enrichment protocol, optimized for HBV-host chimeric fragments, substantially improved recovery of integration junctions. Coupling this with Oxford Nanopore long-read sequencing enables precise delineation of breakpoints, reconstruction of complex insertion structures, and resolution of full-length or rearranged viral fragments, features that are inaccessible to short-read technologies. These capabilities are particularly valuable for HBV, where integration frequently involves structurally heterogeneous viral DNA intermediates. Assay accuracy was assessed with three complementary control states: mock infection, pseudo-infection, and an external synthetic plasmid engineered to mimic an HBV integration. To our knowledge, this is the first use of an integration-mimicking external standard in an HBV integration workflow; the plasmid was included in every sequencing batch and processed in 12 dedicated technical replicates, so that sensitivity, specificity and false-positive rates could be measured directly rather than assumed Supplementary Methods. Several design choices were made specifically to reduce bias: HindIII does not cut the HBV genome, so viral-host junctions are captured intact; the enrichment primers target the HBx region, which is the viral region found in the vast majority of HBV integrations, with up to 75% of reported viral breakpoints mapping to the 3′ end of HBx and the adjacent DR1/DR2 elements [6,10]; and every sample was independently enriched and sequenced in triplicate, with the internal standard included in each batch to flag technical drift. Furthermore, the accompanying computational pipeline combines alignment-based detection, structural refinement, and multi-layered genomic annotation to provide a robust framework for investigating HBV integration dynamics within the human genome. The constraints that remain are those inherent to enrichment-based mapping: recovery depends on restriction-fragment size and amplification efficiency, and bulk sequencing cannot resolve how integrations are distributed among individual cells. These points frame the interpretation of the results, and because the same assay, thresholds and controls were applied to every model and time point, comparisons between them remain internally consistent. A formal benchmark against an established integration-detection method, such as hybrid-capture sequencing, was not performed. Specificity was assessed instead through mock infection, pseudo-infection and the integration-mimicking plasmid, and the same assay, thresholds and controls were applied to every sample. The observed distribution also reflects detection efficiency as well as intrinsic integration preference: HindIII site density, amplicon length, GC content and mappability should act in the same direction across samples. To separate detection efficiency from integration preference, a matched null model was implemented in which each of the 666 nuclear integrations was compared with 100 random positions drawn from the same chromosome within HindIII fragments of similar length and GC content (Supplementary Table S5). Enrichment in CpG islands, regulatory elements and protein-coding genes, and depletion of repetitive elements, all remained significant (p<0.001) and were reproduced in mpPHHs (p<0.001); in HepDE19, CpG-island (q=0.021), regulatory-element (q=0.008) and protein-coding (q=0.003) enrichment also survived matching, whereas in HepG2-NTCP these comparisons were not significant, consistent with the per-model tests. Two consequences of the experimental design should also be noted. First, the three mpPHH wells per condition are technical replicates from a single mouse, so model-based confidence intervals for mpPHH describe culture-level rather than mouse-to-mouse variability, and the pre-infected comparison rests on two donor mice. Second, sequencing depth does not explain the burden differences between models: mapped-read counts were negatively correlated with integration counts across the 46 integration-bearing samples (Spearman ρ = −0.57, p<0.001), and mpPHH libraries were approximately fourfold smaller than HepG2-NTCP libraries (median 134,832 versus 522,585 mapped reads - something explained by the fact that these samples also had mouse-derived reads that were removed from the analysis). Adding log(total mapped reads) as an offset in a sensitivity analysis restricted to those samples did not attenuate the model effect (mpPHH versus HepG2-NTCP IRR 20.9, 95%CI 13.9-31.8, versus 8.0, 95%CI 5.4-12.0 without offset on the same samples; Supplementary Table S5), and a mixed model with condition as a random effect gave an IRR of 7.9 (95%CI 5.0-12.5).

### 4.2 HBV Integration Dynamics: Timing, Recurrence, and Biological Implications

#### 4.2.1 Early Emergence and Detection at Later Time Points

Across all experimental systems, HBV integrations emerged early, detected at 1dpi, peaked at 3dpi, and subsequently declined. Importantly, most integrations detected at later time points were also detected within the first 72 hours. In mpPHHs, 74.6% of integrations detected at 14dpi were also detected during the first three days of infection. This temporal pattern is consistent with HBV integration being most active during early infection. However, a previous study in HepG2-NTCP and Huh7-NTCP cells did not report a post-peak decline in integration events [6]; the difference may reflect the models, inoculum, time points, sequencing approach (Sanger vs. long-read sequencing) or normalization used. Because these are bulk-sequencing data, detection at later time points also cannot be distinguished from ongoing integration, sampling or selective retention of integration-bearing cells.

We speculate that a “shock-to-stability” process may contribute to this dynamic. We hypothesize that initial infection triggers a burst of DNA damage, including double-strand breaks (DSBs), oxidative stress, and replication stress, creating a permissive environment for HBV integration via NHEJ/MMEJ pathways. Many early integrations may be deleterious, potentially disrupting essential genes or regulatory circuits and leading to apoptosis or negative selection of heavily affected cells. Under this model, surviving cells would harbor integrations in non-essential or transcriptionally stable regions that do not severely compromise hepatocyte function. This proposed model is consistent with the observed reduction in new integration events after 3dpi and the relative stability of early-established integrations, in line with previous findings [6,11].

Building on this, we speculate that HBV integration may be considered in terms of two compartments. Compartment A comprises early, high-stability integrations established within 72 hours, occurring preferentially in transcriptionally active or epigenetically stable chromatin. These events were detected more consistently at later time points and may represent candidates for long-term clonal expansion and early driver events in hepatocyte transformation. Compartment B comprises later integrations (after 3dpi), which are fewer and exhibit variable stability, potentially reflecting secondary infection waves or non-canonical entry pathways. These compartments are proposed as a conceptual framework rather than as experimentally defined entities.

#### 4.2.2 Post-Infection Myrcludex B and HBV Integration

In clinical practice, MyrB is used to treat established HBV infection rather than as pre-exposure prophylaxis, so the clinically relevant question is whether starting entry inhibition after infection reduces integration. In our experiments, MyrB administered from 1 dpi onward did not significantly reduce integration frequency. This observation therefore applies to the post-infection schedule tested and does not imply that entry blockade before inoculation would be ineffective. Several factors may explain the absence of a detectable effect. Although MyrB efficiently blocks new viral entry, it does not affect intracellular replication or the maintenance of cccDNA in already infected cells. Consequently, HBV replication intermediates, including double-stranded linear DNA and other linear forms, remain available as substrates for integration. Integration events frequently arise from active viral DNA replication, and because MyrB does not suppress transcription, linear viral DNA capable of integration continues to be produced. Moreover, it should be investigated whether NTCP blockage or MyrB treatment influences hepatocyte signaling or DNA repair pathways, indirectly modulating integration likelihood. Alternative routes of viral dissemination, such as exosome-mediated transfer, could bypass NTCP-dependent entry and contribute to subsequent integration events. Finally, incomplete inhibition of viral entry, even at low levels, may generate sufficient linear DNA to drive integrations, analogous to the low-level viremia observed in patients on nucleos(t)ide analog therapy. Although raw integration counts for MyrB-treated HepG2-NTCP cells appeared lower (Fig.1A), the fitted model showed a wide confidence interval (IRR 0.75, 95%CI 0.19-2.52) and no statistically significant effect (Fig.1C); we therefore interpret this as the absence of a detectable effect rather than as evidence of benefit. Collectively, these findings indicate that entry inhibition started after infection is insufficient to reduce integration under the conditions tested and highlight the need for complementary strategies targeting viral replication intermediates or early DNA repair mechanisms. Because MyrB was present from 1 dpi onward, spread to naive cells was limited in both systems, so the integrations measured here largely reflect events in the initially infected population rather than repeated rounds of entry.

#### 4.2.3 Genomic Distribution: Functional and Oncogenic Hypotheses

HBV integrations were enriched within regulatory elements and CpG islands. Because CpG islands and regulatory elements both mark open, transcriptionally permissive chromatin, this enrichment may partly reflect the accessibility of the integration substrate rather than CpG-island biology per se, and the methylation status of these islands was not measured. The distribution is nevertheless compatible with integration into transcriptionally active regions, which could influence gene regulation and chromatin stability, although the present data do not establish a direct functional impact. We hypothesize that this early and stable establishment of integrations could represent a strategy for immune modulation. Although integrations are not required for viral replication, they may generate persistent sources of viral antigens that could continuously stimulate the immune system, potentially promoting T-cell exhaustion. Thus, we hypothesize that HBV integrations could, in principle, function as “immune decoys”, diverting immune responses toward integration-derived products (such as HBsAg) while cccDNA-driven replication evades clearance and thereby enhancing long-term viral persistence. The present data cannot establish whether integrated HBV sequences retain coding capacity or are expressed: long-PCR enrichment and long-read sequencing resolve each junction at nucleotide resolution, but the assay targets the HBV region amplified by the pan-genotype primers and does not measure viral transcription, so expression of integrated sequences cannot be assessed. This remains a hypothesis: antigen presentation, T-cell function and exhaustion markers were not examined in this study.

Seven mitochondrial integrations were identified across the dataset (three in HepDE19 and four in mpPHHs), targeting COX1 (four sites), ND5 (two sites) and one intergenic position, with 3-41 supporting chimeric reads per site (Supplementary Table S7), in concordance with recent findings by Giosa et al. [16]. In parallel, HBV integrations were enriched in protein-coding regions, including several genes implicated in metabolic pathways. The recurrent targeting of nucleotide metabolism genes raises the possibility that HBV integration contributes to early metabolic rewiring, potentially establishing a pre-cancerous state. Notably, the rapid establishment of integrations during the first days of infection coincides with early metabolic remodeling in infected hepatocytes [34], but the available data do not establish whether integration drives these alterations or whether the two are simply associated. These findings warrant further functional validation to clarify causal relationships between integration and metabolic reprogramming. Single-cell transcriptomes of chronically infected livers confirm that the recurrently affected genes are expressed in hepatocytes, while bulk liver transcriptomes across the chronic hepatitis B phases showed differential expression restricted to five recurrent genes in the most inflammatory phase (Section 3.9); whether integration itself alters their expression warrants further functional studies.

### 4.3 Comparison of Experimental Models

As in prior studies (Table S1), HBV integration burden varied substantially across experimental models. HepG2-NTCP cells exhibited the lowest integration frequency with predominantly transient integrations, whilst HepDE19 cells yielded an integration frequency closer to liver biopsy data but lack the physiological context of natural infection. Conversely, mpPHHs, both de novo infected and pre-infected, fell within the range reported in patient liver biopsies (6.8-10.8 log integrations per liver, median 9.1) [27], at its lower end (Supplementary Table S2), with de novo mpPHHs generating 7.2-fold more unique integrations than HepG2-NTCP cells and displaying the highest proportion of sites detected at later time points (43.67%). In both mpPHH models, integrations were enriched within protein-coding regions, regulatory elements, and CpG islands, with recurrent integration within nucleotide metabolism pathways, indicating that primary human hepatocytes capture the structural features of HBV integration and the genes recurrently affected. Viral load was modulated in HepDE19 cells through a Tet-off system, in which withdrawal of tetracycline induces HBV expression and may also affect cellular stress and transcriptional state; the absence of an association between viral load and integration frequency should therefore be tested in additional models and in more physiological settings before it can be generalised.

The higher integration burden observed in de novo mpPHHs may result from abundant linear viral DNA substrates during early replication and transient activation of host DNA repair pathways; however, direct experimental support for these mechanisms is currently lacking. In addition, a limitation of our current bulk-sequencing approach is the inability to definitively resolve how these independent integration events are distributed across individual cells in the population. The elevated integration diversity observed in the de novo infected mpPHHs could be driven by the high-titer viral inoculum (300 GEQ/cell) utilized during the in vitro infection phase. This heavy exposure could introduce an abundant pool of transient viral DNA fragments that integrate across distinct genomic loci simultaneously prior to any downstream cellular division or population selection, potentially yielding a high density of unique integration events within single infected cells. Thus, future single-cell integration analyses are of the greatest importance in order to address these questions and determine the exact viral copy-number burden per infected hepatocyte.

By contrast, pre-infected mpPHHs (infected inside humanized mice for weeks to months) may have undergone selective loss of heavily integrated cells or saturation thresholds beyond which additional integrations compromise viability. Across both models, temporal analyses indicate that most integrations detected at later time points were already present during the first days of infection; however, bulk sequencing cannot distinguish reduced new integration from loss of integration-bearing cells or sampling effects.

These observations suggest that metabolic and oncogenic consequences of HBV integration should be further investigated using larger cohorts to increase statistical power and better define the scope and reproducibility of these effects by incorporating additional variables, including HBV genotypes and mutants.

## Abbreviations

HBV: Hepatitis B Virus
HCC: Hepatocellular Carcinoma
CHB: Chronic Hepatitis B
mpPHHs: Mouse-passaged Primary Human Hepatocytes
mtDNA: Mitochondrial DNA
HBsAg: Hepatitis B Surface Antigen MyrB Myrcludex B
ONT: Oxford Nanopore Technologies
GO: Gene Ontology
FDR: False Discovery Rate
IRR: Integration Read Ratio
NB: Negative Binomial
FE: Fold Enrichment
dpi: Days Post-Infection
cccDNA: Covalently Closed Circular DNA
NTCP: Na+-taurocholate cotransporting polypeptide

## Acknowledgments

Maria Bousali was supported by a three-year Excellence Scholarship awarded by the NOSTOS Foundation - Hellenic Pasteur Institute during her PhD. AWS resources were provided by the National Infrastructures for Research and Technology GRNET and funded by the EU Recovery and Resiliency Facility. This work was supported by NIH grants R21AI176944, R21AI176944-S1, R01AI181682, R56AI182395, and DP1DK139804 to Eleftherios Michailidis; R01AA027327 and P01HL160472 to Ype P. de Jong.

## Author Contributions

- Maria Bousali (MB): Conceptualization; Methodology: DNA purification, Target Enrichment, Library Preparation, Sequencing, Bioinformatics Analysis, Statistical Analysis; Software; Validation; Formal analysis; Investigation; Data curation; Writing - original draft; Writing - review & editing; Visualization; Project administration.
- Georgios Dangas (DG): Methodology: time course experiments, help with mpPHH processing, HBV infections, treatments, harvests, DNA extraction; Investigation; Writing - review & editing.
- Georgia Papadopoulou (GPapadopoulou): Methodology: help with DNA purification, help with negative controls processing - infections - harvests; Writing - review & editing.
- Vasiliki Pogka (VP): Methodology: help with DNA purification, help with Library Preparation; Resources: lab logistics and ordering of reagents; Writing - review & editing.
- Antonis Athanasiadis (AA): Methodology: HepDE19-derived samples, help with mpPHH processing; Writing - review & editing.
- Evgenia Moschogianni (EvM): Methodology: maintenance of the cell lines in culture, help with mpPHH processing; Writing - review & editing.
- Taylor M. Shue (TMS): Methodology: help with fluorescent imaging; Writing - review & editing.
- Kenneth C. Levenson (KCL): Methodology: help with mpPHH processing; Writing - review & editing.
- Yichen Zhou (YZ): Methodology: mouse work part, help with mpPHH processing; Writing - review & editing.
- Chenhui Zou (CZ): Methodology: mouse work part, transplantations; Writing - review & editing.
- Dimitrios Paraskevis (DP): Methodology: Validation; Writing - review & editing.
- George Papatheodoridis (GP): Methodology: Validation; Writing - review & editing.
- Urania Georgopoulou (UG): Methodology: help with DNA purification, help with negative controls processing - infections - harvests; Validation; Resources; Writing - review & editing.
- Ype P. de Jong (YPJ): Methodology: lead mouse work part, mpPHH isolation; Resources; Writing - review & editing; Funding acquisition.
- Eleftherios Michailidis (EM): Methodology: lead time course experiments, help with mpPHH processing, HBV infections, treatments, harvests, DNA extraction; Investigation; Resources; Validation; Writing - review & editing; Resources; Funding acquisition.
- Timokratis Karamitros (TK): Conceptualization; Methodology: lead DNA purification, Target Enrichment, Library Preparation, Sequencing, Bioinformatics Analysis, Statistical Analysis; Software; Validation; Investigation; Resources; Data curation; Writing - original draft; Writing - review & editing; Project administration; Funding acquisition; Supervision.

## Data Availability Statement

Datasets supporting the findings of the present study have been deposited in the European Nucleotide Archive (ENA) and will become available upon acceptance of the manuscript.

